# The vertical dimension of snow algal blooms: Implications for biomass estimates and snow reflectance

**DOI:** 10.64898/2026.12.07.772060

**Authors:** Pablo Almela, Jeff R. Havig, Scott Hotaling, James J. Elser, Trinity L. Hamilton

**Affiliations:** Plant and Microbial Biology, University of Minnesota, St. Paul, MN 55108, USA; Department of Earth and Environmental Sciences, University of Minnesota, Minneapolis, MN 55455, USA; Department of Wildland Resources, Utah State University, Logan, UT 84322-5210, USA; Flathead Lake Biological Station, University of Montana, Polson, MT 59860-6815, USA; The Biotechnology Institute, University of Minnesota, St. Paul, MN 55108, USA

## Abstract

Snow algae are widespread across alpine and polar regions, where they reduce snowpack albedo and accelerate melt. However, snow algae are typically treated as a two-dimensional surface phenomenon, with their vertical organization within the snowpack often overlooked. Here, we examine the vertical organization of snow algal blooms and its implications for biomass estimates and snow optical properties across mountain snowfields in the western United States. We identify three distinct vertical distribution patterns, with substantial algal biomass occurring below the snow surface even when algae were not visible at the surface. In some locations, pigment maxima occurred between 4 and 10 cm below the surface. Sampling only the upper 2 cm overlooked, on average, 39.5% of the estimated algal carbon stocks within the upper 4 cm of the snowpack. Surface reflectance reductions relative to snow without visible algae averaged 23.9%, 45.8%, and 35.3% in surface, vertically distributed, and subsurface blooms, respectively. Subsurface astaxanthin concentrations were negatively associated with surface reflectance even after accounting for surface astaxanthin concentrations and liquid water content, indicating that the algal biomass relevant to snow surface optical properties extends beyond the immediate surface. Furthermore, the agreement between optically derived and measured algal abundance depended on both vertical bloom organization and sampling depth, highlighting a potential source of uncertainty in remote-sensing estimates. Together, our findings reveal important limitations of the predominantly surface-based characterization of snow algal blooms. As snow-covered ecosystems continue to decline under a warming climate, accounting for the vertical organization of these biological systems may be essential to better quantify their biomass, understand their contribution to snowpack carbon cycling, and characterize their role in snow darkening.

## INTRODUCTION

Permanent and seasonal snow cover extends over up to 35% of the Earth’s land surface (Hell et al., 2013). Mountain snowpacks play a critical role in the global hydrological cycle by storing water during winter and releasing it during spring and summer. Globally, snowmelt accounts for an estimated 11–18% of total runoff (Gao et al., 2026), and nearly two billion people live in river basins where snowmelt is potentially critical for meeting water demand (Mankin et al., 2015). In the western United States, snowmelt accounts for approximately 70% of annual runoff across mountainous regions (Li et al., 2017).

Beyond their hydrological importance, mountain snowpacks are biologically active ecosystems where organic carbon and nutrients accumulate (Hotaling et al., 2021). In mountain catchments, snowmelt also represents a major period of carbon export to downstream ecosystems (Clow et al., 2023). As climate change alters snow accumulation, persistence, and melt timing (Qin et al., 2020), understanding the biological processes that influence snowmelt and carbon and nutrient pools within the snowpack becomes increasingly important.

Among the organisms inhabiting snow-covered ecosystems, snow algae are of particular interest because of their contribution to both snowpack biogeochemistry and snowmelt. These microorganisms form extensive blooms on seasonal and glacial snowpacks in alpine and polar environments during spring and summer (e.g., Procházková et al., 2019; Hoham & Remias, 2020; Engstrom et al., 2020), where they contribute to primary productivity and represent a source of organic carbon and nutrients for other organisms inhabiting these ecosystems (Hotaling et al., 2021). Snow algae also reduce snow albedo through the production of light-absorbing pigments (e.g., astaxanthin and chlorophyll-*a*; Hoham & Remias, 2020; Hamilton and Havig, 2020; Almela et al., 2026a,b). By darkening the snow surface, snow algal blooms enhance solar energy absorption and accelerate melt (Ganey et al., 2017; Engstrom et al., 2022; Healy & Khan, 2023).

Snow algal blooms are commonly described as a surface phenomenon and sampling is typically biased towards visible pigments (e.g., red, green) at the snow–air interface (e.g., Painter et al., 2001). Many studies have sampled the upper 0–2 cm of snow, where visible blooms are typically observed and where snow algae has generally been assumed to exert its strongest influence on snow optical properties (e.g., Engstrom et al., 2022; Onuma et al., 2022; Halbach et al., 2022; Di Mauro et al., 2024; Healy and Khan, 2024). However, the occurrence of snow algae below the surface has been recognized since some of the earliest descriptions of these blooms. MacMillan (1861), drew on earlier observations to note that apparently white snow could display red coloration when disturbed and described algal masses extending to considerable depth within the snow. More than a century later, studies have documented the presence of algal cells below the surface, with observations extending to depths of 10 cm and occasionally deeper (Thomas, 1972; Greinde, 1983; Khan et al., 2021; Engstrom et al., 2022; Ono et al. 2025). Recent studies have also examined differences in algal communities between surface and subsurface snow layers (Ono et al., 2026).

Despite these longstanding observations, how snow algae are vertically organized remains poorly understood. Although recent research has renewed interest in the migration and redistribution of snow algae within the snowpack (de Vries et al., 2026), little is known about how algal cells are distributed with depth within natural blooms or whether visible surface coloration indicates the amount of algal material present below the surface. Snow algae can remain metabolically active beneath several centimeters of snow (Ezzedine et al., 2023), indicating that subsurface layers can represent biologically relevant habitats. Yet, the extent to which surface-based sampling overlooks algal biomass remains largely unknown. This may have important implications not only for estimates of algal abundance but also for our understanding of the contribution of snow algae to carbon pools in snow-covered ecosystems.

The vertical organization of snow algal blooms may also be important for their optical impact. Algae occupying different depths may contribute differently to the surface optical signal because irradiance declines rapidly with snow depth and overlying snow modifies the propagation of reflected radiation (Komárek et al., 1973; Warren, 1982; Libois et al., 2013). Snow algae can remain metabolically active beneath several centimeters of snow (Ezzedine et al., 2023), indicating that subsurface layers can represent biologically relevant habitats. Recent experimental work provided proof of concept that algae positioned beneath the snow surface can influence surface reflectance even when they are not visible (Almela et al., 2025). However, whether different vertical patterns of biomass organization within natural blooms are associated with different surface optical responses remains unresolved. Furthermore, it is unclear how the presence of subsurface biomass influences our ability to estimate algal abundance from surface optical measurements.

Here, we investigated the vertical distribution of snow algal blooms in the upper 10 cm of mountain snowfields across five mountain ranges in the western United States. We quantified pigment concentrations and cell densities with depth to characterize how algal material was vertically organized within natural blooms and the extent to which these distributions extended below the visible surface. We also assessed how sampling depth influences estimates of algal biomass and associated carbon stocks within the snowpack. We then linked these distributions to measurements of hemispherical-directional reflectance factor (HDRF) to determine whether different vertical bloom distributions were associated with different surface optical responses. Finally, we evaluated the sensitivity of remote-sensing indices to snow algae distributed at different depths within the snow column. Together, this framework allows us to test whether the predominantly surface-based characterization of snow algal blooms adequately captures their spatial organization, biomass, and optical influence in mountain snowfields.

## RESULTS AND DISCUSSION

### 1. Vertical structure of snow algal biomass within the snowpack

#### 1.1 Patterns of vertical biomass distribution

Between 26 June and 7 August 2024, we sampled five snowfields exhibiting visible red algal blooms in Oregon (OR), Utah (UT), Montana (MT), and Wyoming (WY) (**Fig. 1A; Table S1**). Since the visible impact of snow algal blooms varies widely within the same snowfield, we collected samples from multiple sites within each snowfield that represented a range of conditions from visible surface darkening to no visible snow algae. Each sample consisted of a 10-cm vertical core and we collected 40 total snow cores (n = 4-11 cores per snowfield). Spherical, red-pigmented algal cells morphologically consistent with the common snow algae species, *Sanguina nivaloides*, were abundant in all samples (**Table S1**), and DNA analyses confirmed that our samples were dominated by *S. nivaloides* (mean 77.5% of algal reads; range 61.4–90.1%), with lower abundances of other snow algae taxa, *Chloromonas alpina* (mean 3.2%; range 0.1–12.5%) and *Chlainomonas sp.* (LC648244.1; 1.6%; 0.0–3.4%; **Fig. 1B**).

**Fig. 1.**
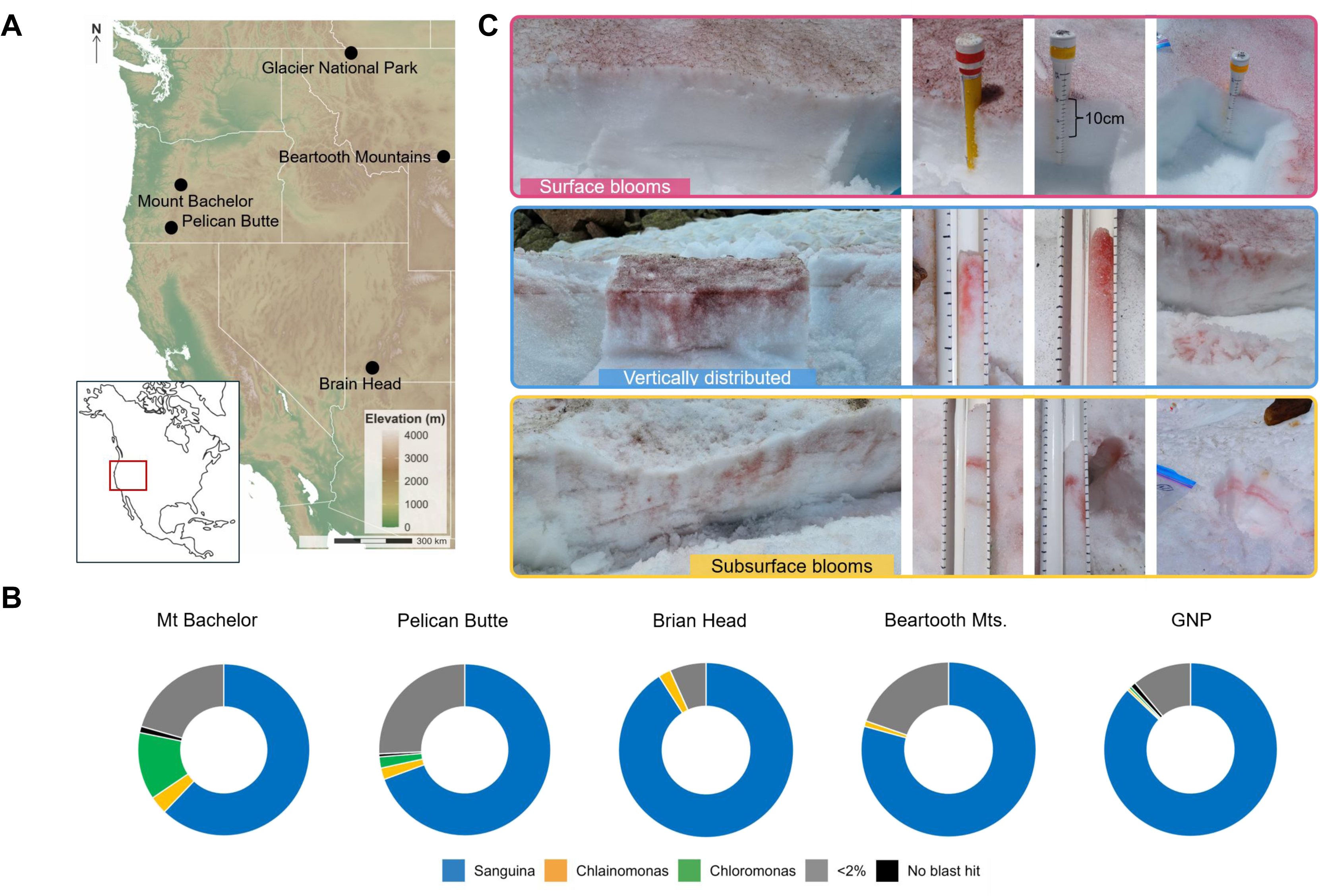
Snow algal blooms, algal community composition, and their vertical distribution within the snowpack. (A) Geographic locations of sampled seasonal snowfields across the western United States, all exhibiting visible red algal blooms. The study sites included Brian Head (Markagunt Plateau, UT), Mount Bachelor (Cascade Range, OR), Pelican Butte (Cascade Range, OR), the Beartooth Mountains (Rocky Mountains, MT–WY), and Glacier National Park (GNP, Rocky Mountains, MT). (B) Relative abundances of snow algae genus recovered from sampling sites. (C) Field observations illustrating the three recurrent patterns of biomass organization identified in this study (top to bottom): surface blooms, vertically distributed blooms, and subsurface blooms.

To characterize the vertical distribution of snow algae within our 10-cm cores, we analyzed pigment concentrations (astaxanthin and chlorophyll-*a*) at 1-cm depth intervals for the first 4 cm and the combined 4 to 10 cm fraction. Hereafter, we use these pigments as a proxy for algal biomass and its vertical distribution. Pigment maxima frequently occurred below the uppermost centimeter, with the mean depth of maximum concentration exceeding 2 cm (**Table S2**). Pigment concentrations across the same 1-cm intervals ranged from 0 to >800 μg L⁻¹ (**Fig. 2**).

**Fig. 2.**
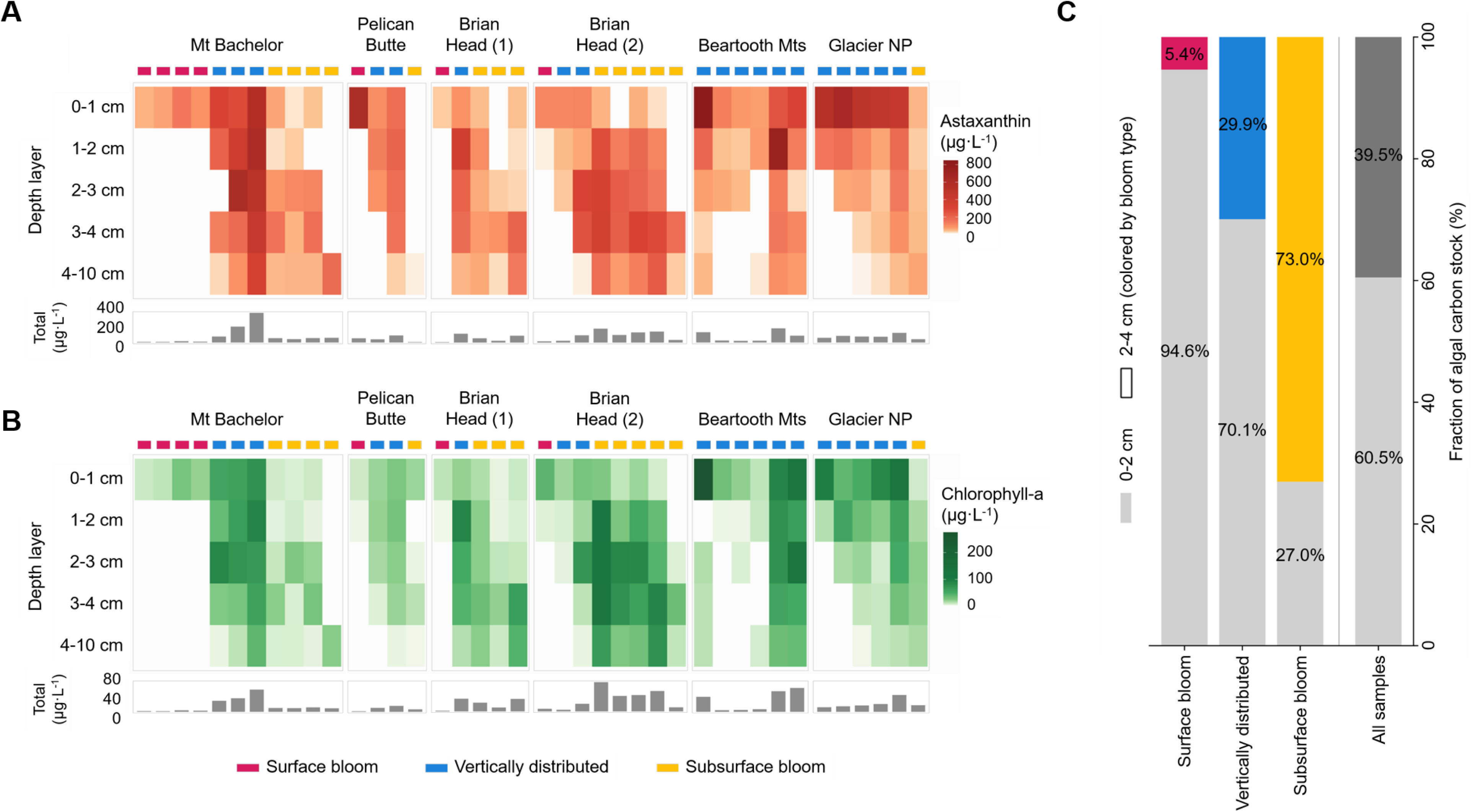
Vertical distribution of algal pigments and carbon stocks. Heatmaps show astaxanthin (A) and chlorophyll-a (B) concentrations (μg L⁻¹) across individual depth intervals and the entire 10-cm snow column (“Total”). Each column represents an individual snow sample, and the colored rectangles above each column indicate its vertical biomass distribution pattern (surface, vertically distributed, or subsurface bloom). Samples are grouped by sampling location and ordered according to these patterns. “Total” concentrations were calculated using the total pigment content and total meltwater volume of the 10-cm snow column and therefore do not correspond to the sum of concentrations from individual layers. (C) Relative contribution of algal carbon stocks in the 0–2 and 2–4 cm snow layers to the total estimated algal carbon stock within the upper 4 cm of the snowpack across the three vertical bloom distribution patterns. Percentages represent the mean fraction of algal carbon overlooked when sampling only the upper 2 cm.

Based on the astaxanthin depth centroid, which represents the pigment-weighted mean depth within the snowpack (see Methods for details), samples were classified into three patterns according to how pigment was distributed with depth (see Methods for details): (1) surface blooms, (2) subsurface blooms, and (3) vertically distributed blooms (**Fig. 1C**).

● (1) *Surface blooms* (n = 7): These profiles had astaxanthin depth centroids of 0.5–0.6 cm, with pigment concentrations highest within the top centimeter and no astaxanthin detected below 2 cm. Within the upper 1 cm, astaxanthin and chlorophyll-*a* concentrations averaged 156.8 ± 197.9 μg L⁻¹ (35.0–598.0) and 19.6 ± 11.9 μg L⁻¹ (9.9–41.1), respectively. When integrated over the total volume of the 10-cm core, including pigment-free deeper snow, concentrations averaged 19.9 ± 20.9 μg L⁻¹ (3.7–65.4) for astaxanthin and 3.0 ± 2.0 μg L⁻¹ (1.6– 7.0) for chlorophyll-*a*. This type of bloom was collected in three areas: Mount Bachelor and Pelican Butte in OR, and Brian Head in UT.
● (2) *Subsurface blooms* (n = 14): These profiles had astaxanthin depth centroids ≥3.0 cm, indicating distributions weighted toward deeper snow layers. Pigment concentration maxima occurred at depths ≥ 3 cm, while surface concentrations remained low (0–66.3 μg L⁻¹ astaxanthin; 0–25.0 μg L⁻¹ chlorophyll-*a* in the uppermost 1 cm). Pigment concentrations in subsurface blooms were higher than those observed in surface blooms, with averaged concentrations of 88.7 ± 60.6 μg L⁻¹ (6.9–219.0) and 26.7 ± 22.5 μg L⁻¹ (6.7–81.4) for astaxanthin and chlorophyll-a, respectively (**Fig. 2**). Subsurface blooms were collected at all sampled sites except in the Beartooth Mountains.
● (3) *Vertically distributed blooms* (n = 19): These profiles had intermediate astaxanthin depth centroids of 0.8–2.6 cm and were characterized by pigments extending across multiple depth intervals, with maximum concentrations typically occurring between 1 and 3 cm. Vertically distributed blooms contained the highest overall pigment loads, with average concentrations of 122.9 ± 103.2 μg L⁻¹ for astaxanthin (25.4–463.8) and 26.8 ± 19.8 μg L⁻¹ for chlorophyll-*a* (4.5–65.7). This type of profile was collected at all sampled sites.

The occurrence of these organizational patterns across snowfields in mountain regions separated by hundreds of kilometers indicates that vertical distribution of algal biomass is a recurring feature of blooms. This interpretation is further supported by a previous regional-scale survey across the Cascade Range and Rocky Mountains, in which chlorophyll-*a* maxima occurred within the upper 2.5 cm (of a 12.5-cm snow core) in only 47% of sampled blooms (n = 257; Almela et al., 2026b). Together, our results reinforce the view that snow algal blooms should be considered three-dimensional systems, in which algal biomass can be structured across multiple depths rather than restricted to a narrow layer visible at the snow surface.

#### 1.2 Potential mechanisms underlying vertical structuring

The prevalence of subsurface biomass raises the question of whether vertical positioning reflects active migration, passive transport, or a combination of both processes. Snow algae have been hypothesized to migrate through the interstitial water network of the snowpack during a motile, flagellated stage (Painter et al., 2001; Hoham and Remias, 2020), a mechanism supported by recent field and laboratory observations (Rea and Dial, 2024; Détain et al., 2025; Ono et al., 2025). Alternatively, vertical distributions may arise through passive redistribution during snowpack melt and water percolation, including the downward transport of cells during rainfall events (Grinde, 1983), although cell attachment to ice grains may inhibit such leaching (Ezzedine et al., 2023). In either case, snowpack structure and meltwater connectivity are likely to influence the accumulation and persistence of biomass below the snow surface.

In our samples, snow algal cells predominantly exhibited cyst-like, non-motile morphologies suggesting that active migration was unlikely to explain the observed vertical organization. The presence of significant subsurface cell counts may instead indicate that cell redistribution within the snowpack depends on sufficiently large, interconnected meltwater pathways. Such a mechanism is plausible because active swimming is likely only possible in the liquid layer surrounding ice crystals, and water flow velocities within snowpacks are likely to exceed algal swimming speeds (de Vries et al., 2026). However, subsurface populations need not result solely from downward redistribution. Cells may already occur at depth and undergo pigment changes *in situ* as local conditions change during snowmelt. Thus, the observed vertical patterns may reflect a combination of cell migration, meltwater-mediated redistribution, persistence of subsurface populations, and depth-dependent physiological changes.

Astaxanthin concentrations were significantly correlated with algal cell densities (**Table S3**) when calculated cumulatively over the upper 0–1, 0–2, 0–3, and 0–4 cm of the snow column (R² = 0.53–0.65, *P < 0.0001* in all cases), indicating that astaxanthin profiles tracked the distribution of algal cells although cell distribution and pigmentation were not completely coupled. We observed consistent depth-dependent shifts in pigment composition within the snowpack (**Fig. 2AB**). These observations indicate that physiological characteristics of cells may remain highly responsive to local microenvironmental conditions, even if the spatial arrangement of biomass within the snowpack is primarily controlled by physical transport. Indeed, the astaxanthin-to-chlorophyll-*a* ratio decreased systematically from surface to subsurface blooms (mean values: 9.4, 5.0, and 3.8 for surface, vertically distributed, and subsurface blooms, respectively; **Table S2**). Because cell densities were available only for the upper 4 cm, pigment content per cell was calculated over this depth range. Astaxanthin content per cell was similar among the three vertical distribution types, whereas chlorophyll-*a* content per cell tended to be higher for samples with pigment distributions centered deeper in the snowpack (**Table S4**), although differences among groups were not statistically significant (*P > 0.05*). Thus, lower astaxanthin-to-chlorophyll-*a* ratios at depth reflect a greater relative contribution of photosynthetic pigments compared to photoprotective pigments.

The observed decrease in astaxanthin-to-chlorophyll-*a* ratio with depth is consistent with strong light attenuation within the snowpack (Komárek et al., 1973; Gorton & Vogelmann, 2003). Light availability has been proposed as a primary control on pigment synthesis in snow algae (Thomas, 1972), which would be consistent with portions of alpine red-snow populations inhabiting deeper snow layers where cells are exposed to lower irradiance (Remias et al., 2005). Under these reduced light conditions, increased investment in photosynthetic pigments (e.g., chlorophyll-*a*) may promote lower astaxanthin-to-chlorophyll-*a* ratios, while surface populations remain exposed to higher irradiance and associated stress, favoring a greater relative abundance of protective carotenoids such as astaxanthin (Zheng et al., 2020).

### 2. Overlooking subsurface biomass leads to underestimation of snow algal abundance

The presence of substantial algal biomass below the snow surface raises questions about the extent to which conventional surface sampling captures the amount of algal biomass within the snowpack. This has important implications not only for the characterization of snow algal blooms but also for estimates of algal carbon stocks and our understanding of the biogeochemical role of snow algae in snow-covered ecosystems.

To evaluate the consequences of overlooking subsurface biomass, we estimated areal algal carbon stocks at different integration depths using our depth-resolved cell abundance data (see Methods). Sampling only the upper 2 cm of the snowpack overlooked, on average, 39.5% of the estimated algal carbon present within the upper 4 cm (**Figure 2C**). However, the magnitude of this underestimation differed considerably among the different vertical distribution of the algal biomass, averaging 4.7 ± 2.8%, 27.6 ± 16.0%, and 73.0 ± 14.8% in surface, vertically distributed, and subsurface blooms, respectively. Extending the sampling depth from 2 to 4 cm increased estimated algal carbon stocks by an average of 5.0%, 45.0%, and 444.1%, respectively (**Table S5**). In individual samples, up to 94.5% of the estimated algal carbon occurred between 2 and 4 cm below the snow surface.

Mean estimated algal carbon stocks within the upper 4 cm were 0.55, 2.36, and 1.18 g C m⁻² in surface, vertically distributed, and subsurface blooms, respectively (**Table S5**). Interestingly, while mean algal carbon stocks were almost twice as high in surface blooms as in subsurface blooms when considering only the upper 2 cm (0.52 and 0.29 g C m⁻², respectively), the opposite pattern emerged when integrating the upper 4 cm (0.55 and 1.18 g C m⁻², respectively). Thus, shallow sampling can not only underestimate algal carbon stocks but also lead to contrasting interpretations of biomass accumulation among snow algal blooms. To illustrate the magnitude of the overlooked carbon pool at a larger spatial scale, we extrapolated our estimates to a reference area of 0.1 km², following Hotaling et al. (2021). Assuming continuous bloom coverage, although blooms are often patchily distributed in natural snowfields, sampling only the upper 2 cm would overlook approximately 3, 83, and 89 kg of algal carbon in surface, vertically distributed, and subsurface blooms, respectively. The amount of overlooked carbon could be even greater, as these estimates do not account for algal biomass below 4 cm.

Given the widespread occurrence and abundance of snow algae, their productivity is of interest to global carbon budgets (Williams et al., 2003). At a regional scale, snow algae can represent a substantial fraction of the particulate carbon pool in mountain snowfields, contributing on average 33% and in some samples more than 80% of total particulate carbon (Klip et al., 2026). Our findings suggest that the contribution of snow algae to carbon pools in mountain snowfields may have been underestimated in studies relying on shallow sampling, particularly given the frequent occurrence of algal pigment maxima below the snow surface (Almela et al., 2026b). This has implications beyond estimates of algal biomass, as organic matter produced by snow algae represents a source of carbon and nutrients for other organisms inhabiting these ecosystems (Hotaling et al., 2021). Globally, snowmelt accounts for an estimated 11–18% of total runoff, with this contribution reaching 58–74% in mid-latitude mountain regions (Gao et al., 2026), illustrating the hydrological connectivity between snow-covered and downstream ecosystems. Accounting for subsurface biomass may therefore change our understanding of the amount of organic carbon potentially available to heterotrophic microorganisms within the snowpack or exported to soils and downstream aquatic ecosystems during snowmelt. As seasonal snow cover declines under a warming climate, determining how much organic carbon is produced, retained, and exported from these ecosystems becomes increasingly important. However, the contribution of subsurface algal populations to these processes remains largely unknown.

### 3. Influence of vertical algal distribution on snow reflectance

The high reflectivity of snow cover relative to most natural surfaces plays a critical role in the Earth’s energy balance (Barry, 2002). The presence of light-absorbing particles (LAPs), whether abiotic or biotic, reduces this reflectivity by enhancing solar radiation absorption and increases snowmelt rates (Skiles et al., 2018). Compared to abiotic particles, the effects of biological LAPs have received less attention (Hotaling et al., 2021).

Snow spectral reflectance, measured here as hemispherical-directional reflectance factor (HDRF), showed patterns consistent with the presence of algae, with distinct absorption dips in the visible range (**Fig. 3A**), including a pronounced reduction between 400–550 nm associated with carotenoid absorption and a secondary feature around ∼660 nm corresponding to chlorophyll-*a*. Similar spectra were observed across sites, highlighting the dominant role of astaxanthin in shaping the optical signature of red snow algal blooms (e.g., Thomas and Duval, 1995; Gorton et al., 2001; Remias, 2012; Davey et al., 2019; Almela et al., 2026a). These characteristic snow algal absorption features were detected even when pigment maxima occurred within the 4-10 cm layer (n = 4 of 14 subsurface blooms) and surface pigment concentrations were minimal. This finding indicates that subsurface algae can influence surface HDRF even when buried several centimeters below the snow surface.

**Fig. 3.**
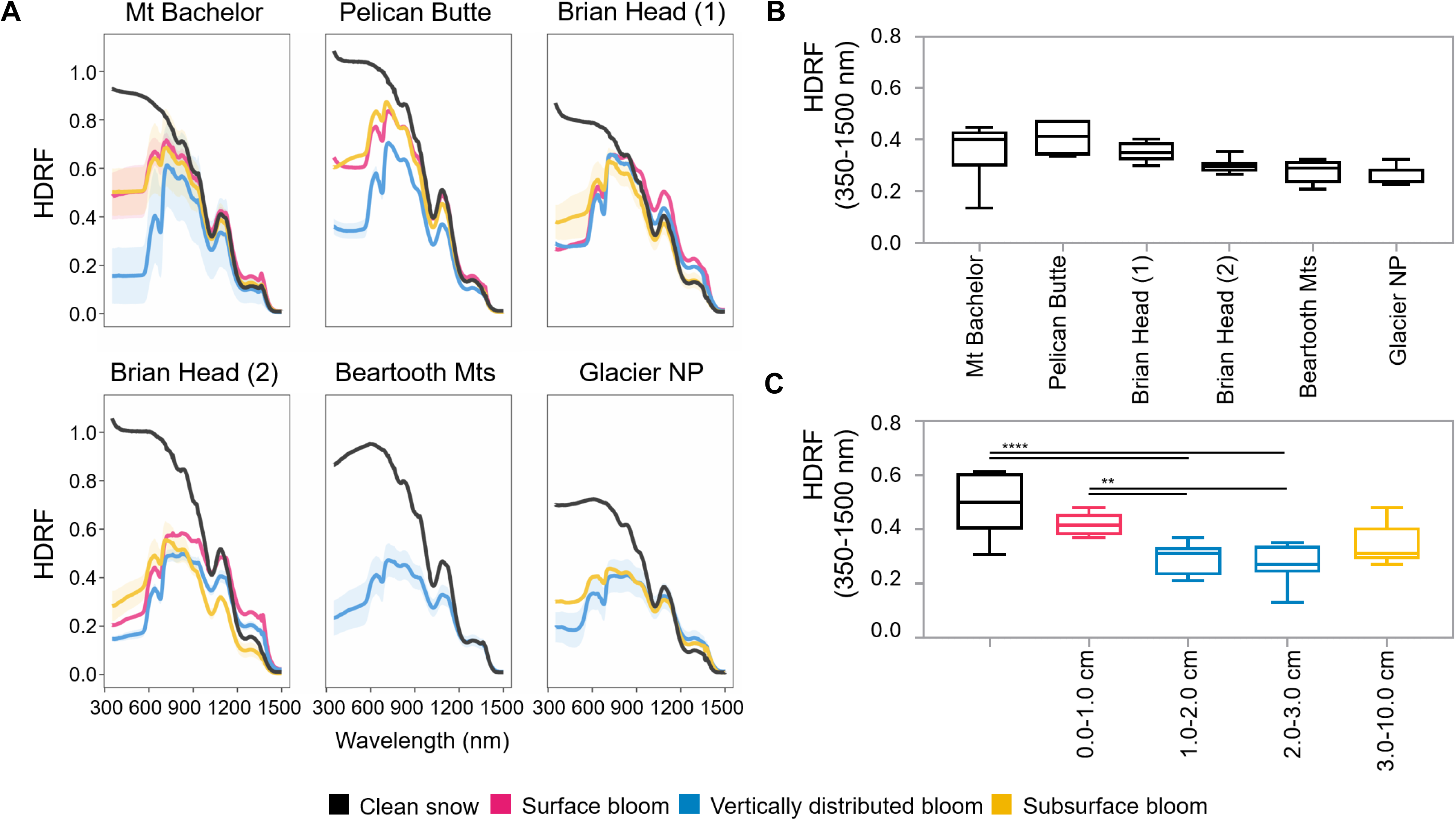
Spectral reflectance across vertical biomass distributions. (A) Spectral reflectance patterns from 350 to 1500 nm of samples from seasonal snowfields across the western United States, representing surface (0–1 cm), vertically distributed (1–2 cm), and subsurface (3–10 cm) snow algal blooms, along with clean snow reference measurements (described in methods). (B) Reflectance averaged over 350–1500 nm, by site. (C) Mean reflectance for vertical distribution patterns (left) and reflectance normalized to total astaxanthin content (right), for the different vertical biomass distribution patterns. Boxplots represent median and interquartile range, and error bars represent the SD of the mean. Asterisks (*) indicate significant differences between color groups (*, *P < 0.05*; **, *P < 0.01*; ***, *P < 0.001*), as determined by a Kruskal–Wallis test followed by Dunn’s multiple comparison test.

HDRF varied significantly among sites (*P* < 0.01) with mean reflectance ranging from 0.25 ± 0.04 in GNP to 0.41 ± 0.08 in Pelican Butte (**Fig. 3B; Table S6**). Differences were also observed among pigment distribution categories (*P* < 0.001) with the highest reflectance for surface blooms (0.41 ± 0.04) followed by subsurface blooms (0.35 ± 0.07). Vertically distributed blooms exhibited the lowest reflectance (0.28 ± 0.06), and thus the greatest darkening. Indeed, relative to nearby “clean snow” (i.e., snow without visible red algae), these patterns corresponded to mean HDRF reductions of 23.9 ± 9.1% for surface blooms, 35.3 ± 14.9% for subsurface blooms, and 45.8 ± 11.6% for vertically distributed blooms. These values are similar to previous studies that report a ∼13–40% reduction of reflectance by red blooms (Thomas and Duval, 1995; Lutz et al., 2014, 2016; Ganey et al., 2017). However, direct comparisons are limited by methodological differences, particularly the sampling depth used to assess cell densities and/or pigment content, which may bias biomass estimates by overlooking deeper layers.

We further characterized HDRF patterns in relation to the depth of the astaxanthin centroid within the snowpack. Reflectance was highest when pigments were concentrated in the uppermost centimeter of the snowpack, then decreased as the pigment distribution shifted deeper, reaching its lowest values at 2–3 cm (*P < 0.01*; **Fig. 3C**). Interestingly, reflectance increased again in profiles with deeper pigment distributions. This increase occurred despite subsurface blooms containing substantially more astaxanthin and chlorophyll-*a* than surface blooms. The similar HDRF of surface and subsurface blooms despite these differences in pigment concentration suggests that the optical effect of algal pigments may depend not only on their concentration but also on their vertical position within the snowpack. Pigments concentrated near the snow surface can strongly affect reflected radiation even at relatively low concentrations. However, the higher pigment concentrations observed in subsurface blooms may partly compensate for the expected decrease in their optical influence with depth.

To further assess the contribution of subsurface algal biomass to surface reflectance, we modeled HDRF as a function of astaxanthin concentrations in the uppermost centimeter (0–1 cm) and deeper layers (3–10 cm) of the snowpack, while accounting for surface liquid water content and variation among sites (see Methods). Both astaxanthin concentration in the surface layer (*P = 0.002*) and in deeper snow (*P < 0.001*) were negatively associated with HDRF (**Tables S9 and S10**). Together, fixed effects explained 54.1% of the variation in HDRF (marginal R² = 0.54), increasing to 65.4% when site-level variation was included (conditional R² = 0.65). These results provide further evidence that subsurface algal biomass is relevant to explaining variation in surface reflectance, even after accounting for surface pigment concentrations and liquid water content.

However, the amount of algal material differed among vertical distribution patterns, making it difficult to separate the effects of biomass amount and vertical position. In an additional model including total astaxanthin concentration and astaxanthin depth centroid, total astaxanthin was significantly and negatively associated with HDRF (*P < 0.001*), whereas depth centroid was not (*P = 0.63*). Thus, although our results support a contribution of subsurface algal biomass to surface HDRF, they do not establish an independent linear effect of pigment depth after accounting for total pigment abundance. Further work is needed to disentangle the effects of algal abundance and vertical position on snow optical properties.

While the upper 2 cm of snow are often considered the primary drivers of snow optical properties (Engstrom et al., 2022; Onuma et al., 2022; Halbach et al., 2022; Di Mauro et al., 2024; Healy and Khan, 2024), our spectral observations and modeling results indicate that the algal material relevant to surface reflectance extends beyond these layers. As shown in the previous section, restricting sampling to the upper 2 cm can overlook a substantial fraction of algal biomass. Our findings further indicate that this overlooked biomass is relevant to surface snow optical properties. Thus, the depth interval over which algae are quantified may influence our understanding of the relationship between algal abundance and snow darkening. Because our profiles were limited to the upper 10 cm, we cannot exclude the presence of additional algae at greater depths or the potential contribution of these algae to surface reflectance. Accordingly, we recommend that future studies sample at least the upper ∼10 cm of the snowpack to better account for subsurface biomass potentially contributing to surface optical signals.

The importance of vertical bloom organization may extend to future snow conditions. Shifts in snowmelt timing and intensity may alter vertical distribution by modifying meltwater availability, percolation, and snowpack structure. Greater meltwater availability and percolation could favor cell movement or redistribution into deeper snow layers, potentially creating conditions more favorable for subsurface blooms where snow persists long enough to support bloom development. Such changes in vertical bloom organization could, in turn, alter the contribution of snow algae to snow darkening under future snow conditions.

### 4. Remote sensing implications of vertical distribution of algae

The relationship between vertical algal distribution and snow reflectance raises the question of how biomass depth influences spectral metrics commonly employed in remote sensing. To evaluate this, we calculated two complementary indices commonly employed in remote sensing from field-measured HDRF spectra: IB4, a scaled band-depth metric centered on the Sentinel-2 red band (B4) (Gray et al., 2020; Khan et al., 2021), and the normalized difference red–green index (RGND), which quantifies the relative contrast between red and green reflectance (Engstrom et al., 2022) (**Table S7**).

Correlations between IB4 and biomass metrics quantified over different portions of the snow column (0–1, 0–2, 0–3, and 0–10 cm) were strongest when biomass was integrated over the upper 2–3 cm of the snowpack (**Fig. 4A; Table S8**). Including layers deeper than 3 cm did not improve these relationships, suggesting that IB4 primarily captures variation in algal biomass within the upper ∼2–3 cm of the snowpack under our measurement conditions. Although IB4 is designed to capture chlorophyll-related absorption features, it was more strongly correlated with astaxanthin than chlorophyll-*a*, potentially reflecting attenuation of chlorophyll absorption features in carotenoid-rich red blooms (Painter et al., 2001; Gray et al., 2020; Almela et al., 2026a). Consistent with this shallow optical sensitivity, IB4 showed limited sensitivity to differences in biomass distribution below the upper few centimeters of the snowpack (**Fig. 4C**).

**Fig. 4.**
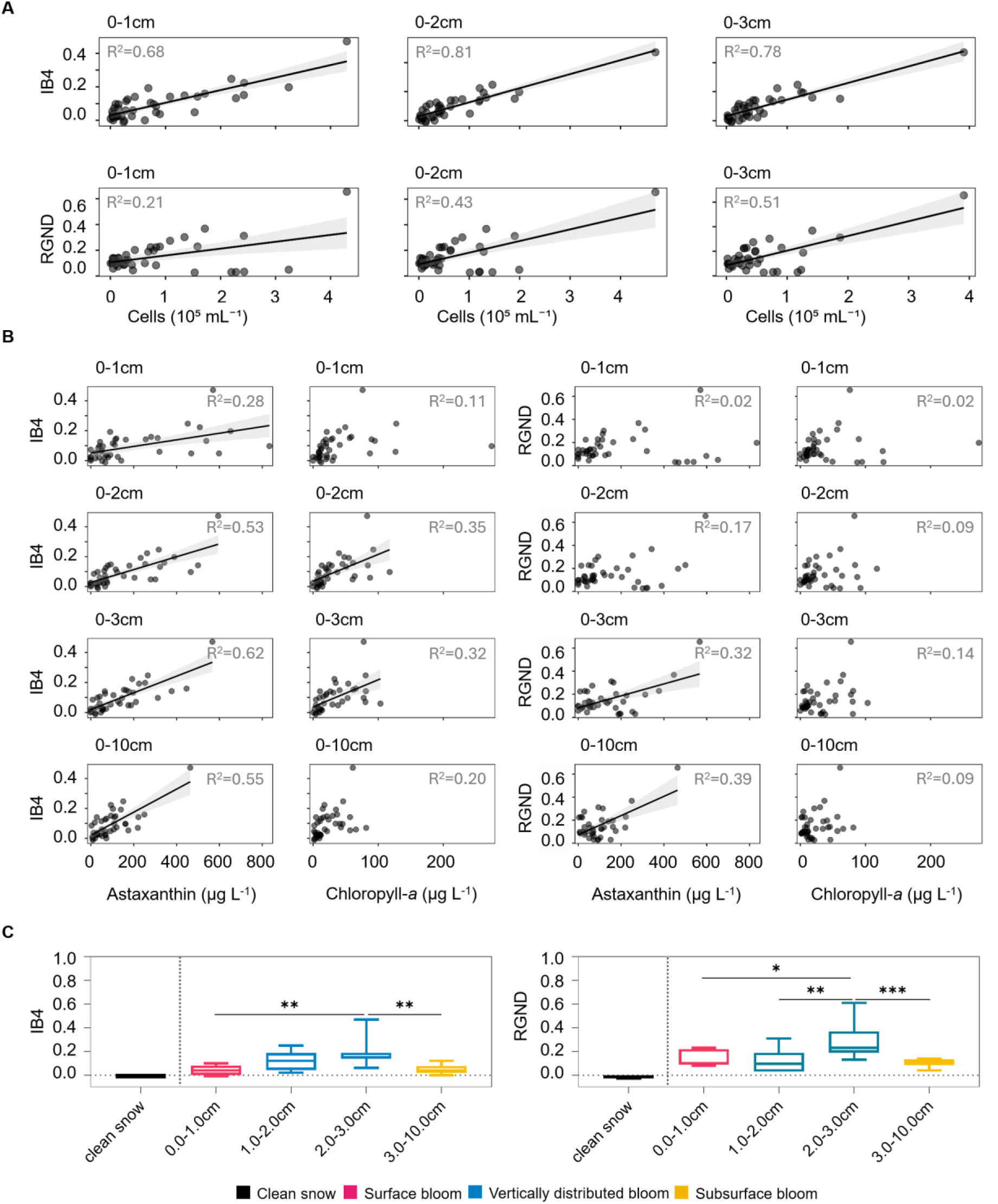
Relationships between spectral indices, pigment concentrations, and vertical biomass distribution. (A) Correlations between IB4 and RGND and cell densities integrated across different depth intervals (0–1 cm, 0–2 cm and 0–3 cm). IB4 is defined as the reflectance of the Sentinel-2 red band (B4), derived through spectral convolution, and RGND as the normalized difference red–green index. (B) Correlations between IB4 and RGND and integrated pigment concentrations (astaxanthin and chlorophyll-*a*) across different depth intervals (0–1 cm, 0–2 cm, 0–3 cm, and total 0–10 cm). Solid lines indicate statistically significant linear relationships, with 95% confidence intervals, after adjustment for multiple comparisons using the Bonferroni correction. Fitted lines are not shown for non-significant relationships. (C) Variation in IB4 and RGND as a function of the vertical position of biomass peaks. Boxplots represent median and interquartile range, and error bars represent the SD of the mean. Asterisks (*) indicate significant differences between color groups (*, *P < 0.05*; **, *P < 0.01*; ***, *P < 0.001*), as determined by a Kruskal–Wallis test followed by Dunn’s multiple comparison test.

In contrast to IB4, RGND showed progressively stronger correlations with cell density as it was integrated over greater depths, with the strongest relationship observed for the upper 3 cm of the snowpack (r = 0.72; *P < 0.001*; **Fig. 4A**). Correlations with astaxanthin exhibited a similar pattern, becoming statistically significant only when biomass was integrated over the upper 3 cm or deeper (**Table S8**). Together, these results suggest that RGND may be more sensitive than IB4 to the presence of subsurface algal biomass under our measurement conditions. RGND also appeared to be more responsive than IB4 to differences in vertical algal distribution.

To further explore the consequences of vertical bloom organization for optically derived estimates of algal abundance, we applied the calibration proposed by Gray et al. (2020). IB4-derived cell concentrations were most strongly related to our measured cell counts in the upper 2 cm of the snowpack and weakened when deeper integrations were considered (r = 0.81 and 0.78 for 0–2 and 0–3 cm, respectively; *P < 0.001*; **Table S7, S8**). However, the agreement between IB4-derived and measured cell concentrations depended strongly on vertical algal distribution and sampling depth. For surface blooms, the mean ratio of IB4-derived to measured cell concentrations increased from 0.21 for the upper 1 cm to 0.79 for the upper 4 cm. In vertically distributed blooms, the ratio was closest to 1 when the upper 2 cm were considered (0.96), whereas in subsurface blooms it decreased from 3.18 for the upper 1 cm to 0.89 for the upper 4 cm.

These results highlight a limitation of using surface optical measurements to estimate algal abundance without considering the vertical organization of blooms. Optically derived estimates may either underestimate or overestimate measured cell concentrations depending on vertical bloom structure and the depth over which biomass is sampled. This represents a potential source of uncertainty for satellite-derived estimates of snow algal abundance (e.g., Takeuchi et al., 2006). More importantly, our findings suggest that calibrations developed without considering vertical biomass distribution may not be equally applicable across different bloom types. Accounting for this hidden dimension may therefore be important when developing and validating remote-sensing approaches to quantify snow algal abundance.

### 5. Conclusions

Snow algal blooms are not simply surface phenomena but vertically structured biological systems whose spatial organization influences their environmental impact (**Fig. 5**). Our findings show that visible surface coloration provides only a partial representation of algal biomass within the snowpack. Restricting sampling to the upper 2 cm can overlook a substantial fraction of algal carbon stocks, particularly in blooms with subsurface biomass. Despite occurring several centimeters below the snow surface, this biomass can contribute substantially to reductions in surface reflectance. Furthermore, the agreement between optically derived and measured algal abundance depends on both vertical bloom organization and sampling depth. Together, these findings reveal important limitations of the predominantly surface-based characterization of snow algal blooms.

**Fig. 5.**
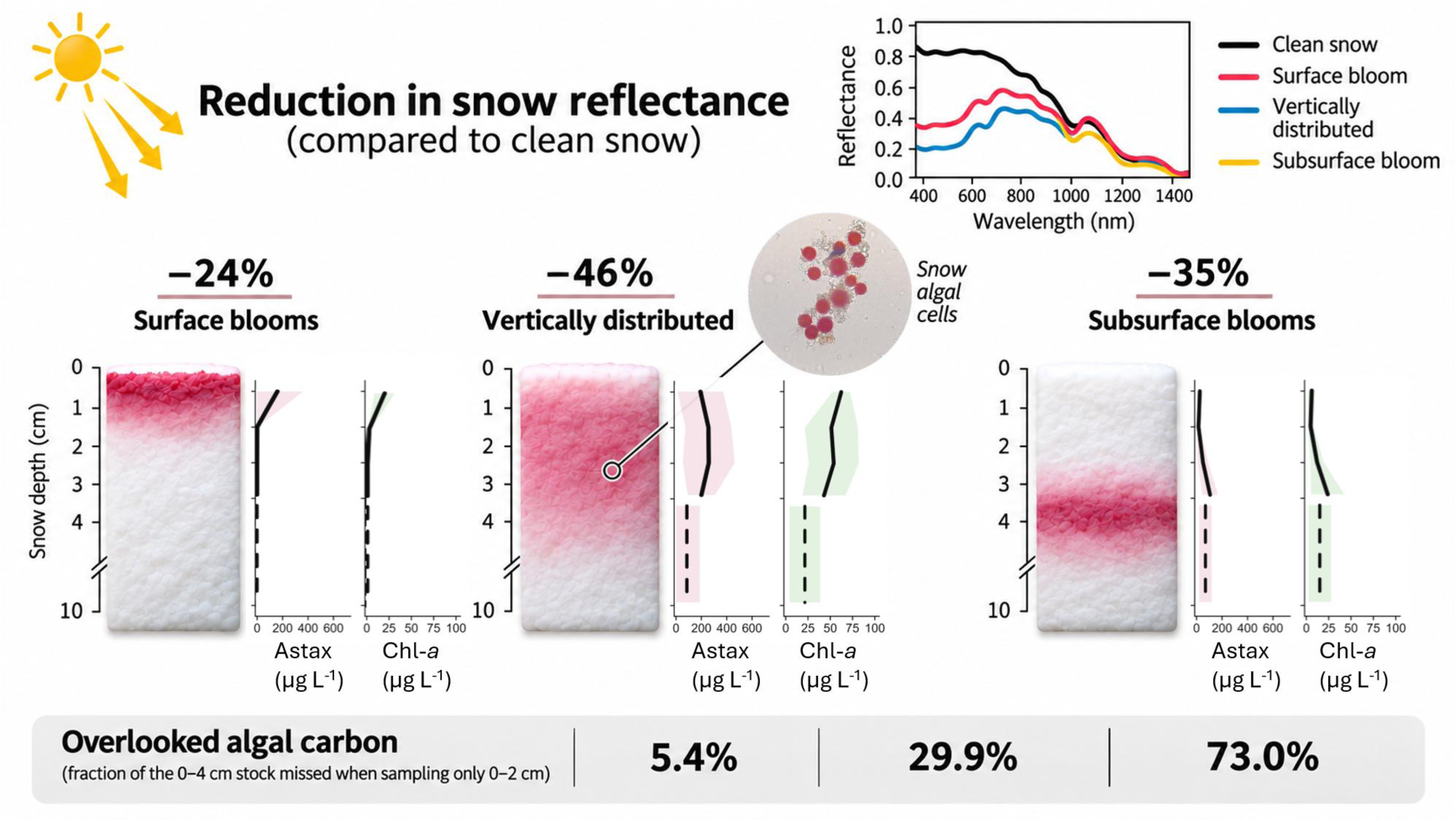
(Graphical abstract). Vertical distribution patterns of snow algal blooms and their implications for algal carbon stock estimates and snow reflectance. Pigment profiles represent mean concentrations across all samples assigned to each bloom type. Concentrations are shown at 1-cm resolution for the upper 4 cm of the snowpack, while dashed lines indicate mean pigment concentrations integrated over the 4–10 cm depth interval. Reductions in surface reflectance are expressed relative to clean snow. Overlooked algal carbon represents the mean percentage of the estimated algal carbon stock within the upper 4 cm of the snowpack that is missed when sampling only the upper 2 cm.

As mountain snowpacks continue to decline under a warming climate, understanding the factors that influence snow persistence and melt is increasingly important, particularly because snowmelt provides a critical source of water during summer dry seasons in many mountain regions. Accounting for the vertical organization of snow algal blooms may therefore be essential to better quantify their biomass, understand their role in snowpack carbon cycling, and characterize their contribution to snow darkening.

## MATERIALS AND METHODS

### Field site description

Between 26 June and 7 August 2024, five seasonal snowfields across multiple mountain regions in western United States exhibiting visually apparent red algal blooms were sampled. The study sites included Brian Head (Markagunt Plateau, UT; 37°41′09.6″N, 112°49′26.4″W), Mount Bachelor (Cascade Range, OR; 43°59′18.5″N, 121°40′59.3″W), Pelican Butte (Cascade Range, OR; 42°30′46.8″N, 122°08′49.2″W), the Beartooth Mountains (Rocky Mountains, MT–WY; 44°58′10.0″N, 109°27′55.0″W), and Glacier National Park (Rocky Mountains, MT; 48°41′33.0″N, 113°44′10.0″W). Sampling dates and additional details are provided in **Table S1**; Brian Head was sampled on two separate dates, whereas all other sites were sampled once.

### Measurements of snow physical properties and spectral reflectance

In the field, snowpack depth was measured at three to five different sites using an avalanche probe, and mean snow depth was calculated. To minimize the influence of underlying substrates on spectral albedo, measurements and sampling were conducted in areas with a snowpack thickness of at least 30 cm. Adjacent to each measurement site, and after the spectral reflectance measurements, snow water content was assessed using the SLF Snow Sensor (WSL, Switzerland). Measurements were conducted at incremental depths from 0 to 4 cm below the surface. A ruler was used to determine sampling depth, and snow layers were sequentially removed with a shovel.

Before excavation of snow samples for laboratory analyses, spectral reflectance (as hemispherical-directional reflectance factor, HDRF) of these sites was measured using an Analytical Spectral Devices (ASD) FieldSpec® 4 hyperspectral spectroradiometer (Malvern Panalytical, USA). Although the instrument measures wavelengths from 350 to 2500 nm, this study focuses on the spectral range of 350–1500 nm, chosen for its biological relevance in capturing the light absorption and reflectance properties of pigments, while avoiding unnecessary extension into the far-infrared region where pigment signals are minimal (e.g. Di Mauro et al., 2024). Measurements were taken with a contact sensor probe that ensures consistent directional readings under uniform light intensity (halogen bulb, 2900 K color temperature), reducing contributions from stray light or temporal shifts in solar radiation. The probe was positioned at the snow surface while minimizing direct pressure to avoid disturbing the upper snow layer. Before each measurement, a white reference was taken using a Spectralon panel under the same contact-probe configuration, and sample measurements were expressed relative to this reference. HDRF was measured in triplicate at each sampling site. To account for variability in snowfield reflectance beyond snow algal blooms, additional measurements were conducted on visually classified clean and dirty snow on each sampling day within the same snowfield. Clean snow was defined as snow lacking visible biological or particulate impurities, with no discernible discoloration. Dirty snow was defined as snow containing visible non-algal impurities (e.g., mineral dust or debris), resulting in grey or brown discoloration but lacking the characteristic pigmentation associated with snow algal blooms.

### Sample collection and cell counts

Sampling was targeted (non-random) to capture the diversity of bloom appearance within each snowfield, including variation in red coloration intensity and surface expression. Because subsurface biomass may not be visually detectable from the snow surface, multiple cores were collected per snowfield and only cores exhibiting red pigmentation somewhere along the vertical profile were retained for analysis.

A 2.5 cm diameter corer was used to collect snow samples from the upper 10 cm at each site where reflectance measurements were conducted. A standardized depth of 10 cm was selected to capture algal material below the commonly sampled upper snow layers. After extraction, the snow core was sectioned into depth intervals with a sterile spatula, separating the upper 4 cm at 1 cm resolution and integrating the remaining 6 cm as a single sample. The snow subsamples were placed in sterile plastic cone tubes and transferred to the laboratory within the next 2–3 h of collection. After melting the sample at room temperature, the volume was recorded and filtered onto ashed (24 h at 400°C) 0.7-μm pore size Whatman GF/F filters, wrapped in aluminum foil and frozen (−20°C) until processing.

Because sample volumes were insufficient to generate separate filters, each filter was divided, with one portion used for pigment analysis and the other for microscopic cell counts. For cell counts, half-filters were transferred to sterile tubes containing 1 mL of isotonic saline (0.85% NaCl, w/v) to minimize osmotic stress during rehydration following freeze–thaw. Filters were rehydrated for 5–10 min on ice. Cells were detached by gentle tube inversion (20–30 times) followed by slow pipetting of the suspension over the filter (10–15 strokes). Vigorous vortexing was avoided to prevent fragmentation of the GF/F matrix. Filters were removed with sterile forceps and rinsed with 0.5 mL saline; the rinse was combined with the initial suspension. 10 µl aliquots were taken from the well-mixed supernatant. Cell counts were conducted by performing 9–16 replicate counts of a haemocytometer chamber (Hausser Scientific, Horsham, PA, USA) under a light microscope (Leitz LaborLux S, with ×10 objective).

### Pigment extraction and analysis

To characterize and quantify pigments in snow algal cells, half of each filter with algal biomass was placed in sterile 15-ml conical tubes, and 5 ml of a 7:2 acetone:methanol solvent was added. Cell disruption was performed by sonication (50% amplitude, 2 min). Samples were stored at −20°C overnight and then sonicated again (50% amplitude, 1 min) and centrifuged (5000 g, 4°C, 10 min). An aliquot of the supernatant was filtered through a Millex® PVDF syringe filter (0.22 μm pore size). The filtered extracts were stored in glass vials at −80°C until further analysis.

To quantify pigment concentrations, 10 μl of total extract was analyzed with an Agilent 1100 series HPLC using a Discovery® 250 × 4.6 mm C18 column (Sigma-Aldrich) with an isocratic mobile phase consisting of 50 : 20 : 30 methanol : acetonitrile : ethyl acetate flowing at 1 ml·min−1. Pigments were identified based on retention time and spectral matching to authentic standards of astaxanthin (3.17 min, 480 nm) and Chla (4.39 min, 662 nm). The amount of compound in each peak was determined by integrating peak areas using OpenLab software (Agilent) and comparing values to those from standard curves prepared for each pigment. Pigment measurements were calculated in volumetric units of melted snow.

### Calculation of astaxanthin depth centroid

The vertical distribution of astaxanthin was summarized using a depth centroid, calculated as the weighted mean depth of the vertical profile. Snow cores were sectioned into five depth intervals (0–1, 1–2, 2–3, 3–4 and 4–10 cm). For the upper four intervals, astaxanthin was quantified separately for each 1 cm section. For the deepest interval (4–10 cm), the reported value corresponds to the total astaxanthin content integrated across the 4-10 cm fraction.

The centroid depth (z_c_) was calculated as:

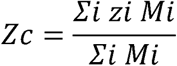

where zi is the midpoint depth of each interval (0.5, 1.5, 2.5, 3.5 and 7.0 cm) and Mi is the astaxanthin content of that interval. This calculation assumes a uniform distribution of astaxanthin within each interval and provides a weighted estimate of the vertical center of mass of biomass within the snow column, but does not increase the effective sampling resolution beyond the original 1-cm intervals. For interpretation, centroid values of 0–0.5 cm corresponded to profiles with biomass maxima in the uppermost 0–1 cm layer, whereas larger centroid values indicated biomass maxima in progressively deeper layers.

### DNA extraction

Samples for DNA extraction were obtained from parallel surface sampling conducted at the same sites and dates using an independent grid-based approach (Klip et al., 2026; Almela et al., 2026b). Briefly, three bloom patches per snowfield were sampled by excavating the upper 7.5 cm within 36 × 36 cm quadrats. Samples from each bloom patch were processed independently throughout DNA extraction, sequencing, and bioinformatic analyses. Snow was placed into a zip-lock bag, and directly transported to a processing station, while being kept cool and dark, processed within 3–6 h. Melted samples were sieved (125 μm Nitex mesh) to remove coarse particles, and an aliquot was filtered onto 0.7 μm Whatman GF/F filters for DNA analysis, wrapped in aluminum foil and frozen (−20°C) until processing.

DNA was extracted from the filter using a DNeasy PowerSoil Kit (Qiagen) according to the manufacturer’s instructions and Almela & Hamilton (2026c). Field blanks were used to assess contamination during sample processing and filtration, while kit negative controls were included to monitor reagent contamination. The field blank was an ashed 0.7-μm pore size Whatman GF/F filter washed with ultrapure (18.2 MΩ) water, and processed using the same equipment and techniques described above. The concentration of DNA was determined using a Qubit DNA Assay kit (Molecular Probes, Eugene, OR, USA) and a Qubit 3.0 Fluorometer (Life Technologies, Carlsbad, CA, USA). No DNA was detected in the negative controls.

### 18S rRNA amplicon sequencing and analyses

DNA was submitted to the University of Minnesota Genomics Center (UMGC) for sequencing using a Nextera XT workflow, 2 × 300 bp chemistry, and the primers 1391f and EukBr targeting the V9 region of the 18S SSU rRNA gene (Amaral-Zettler et al., 2009; Stoeck et al., 2010).

Diversity and community composition were assessed using QIIME 2 v2024.10 (Bolyen et al., 2019). Briefly, cleaned and trimmed paired-end reads were quality filtered and denoised using the DADA2 plugin (Callahan et al., 2016), generating amplicon sequence variants (ASVs). ASVs were aligned using MAFFT (Katoh et al., 2002), and a phylogenetic tree was constructed with FastTree 2 (Price et al., 2010). For community composition analyses, ASVs were subsequently clustered de novo into operational taxonomic units (OTUs) at 97% sequence similarity using the q2-vsearch plugin.

Taxonomy was assigned using q2-feature-classifier (Bokulich et al., 2018) against the SILVA v138 99% 18S reference database (Quast et al., 2012). All non-Chlorophyta sequences were removed from the dataset.

Sequences assigned to Chlorophyta in SILVA were manually validated using BLASTN to confirm or refine taxonomic assignments. For each query, we retained the top-scoring match with 100% query coverage and required a minimum sequence identity of ≥99.4% to be considered a database match, following Lutz et al. (2019). Sequences below this threshold were classified as “no BLAST hit”. When the top BLAST hit corresponded to an “uncultured eukaryote” or “unknown Chlorophyta”, the next best hit based on maximum score was selected to improve the ecological interpretability of the dataset.

### Remote sensing estimates

To evaluate the applicability of our measurements for remote sensing, hyperspectral HDRFs were convolved with the spectral response functions of Sentinel-2A. Chlorophyll absorption was quantified using the scaled area integral of Band 4 (665 nm) relative to Bands 3 (560 nm) and 5 (705 nm), following established methods (Painter et al., 2001; Gray et al., 2020; Khan et al., 2021):

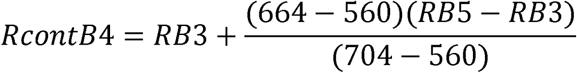

where RcontB4 represents the reflectance of the continuum defined between Bands 3 and 5, and RB3 and RB5 correspond to reflectance in Bands 3 and 5, respectively. The scaled band-depth integral (IB4) was then calculated as:

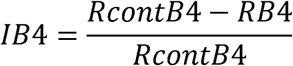

where RB4 is the reflectance in Band 4.

Complementary, and following previous studies that applied this index to assess snow algal reflectance (Engstrom et al., 2022), the red green normalized difference (RGND) was derived from the same hyperspectral measurements after conversion to Sentinel-2 multispectral bands using the MSI relative spectral response (RSR) functions at 1 nm resolution (European Space Agency, 2018). RGND was computed from the resulting band-equivalent reflectance using the red (B4) and green (B3) bands as (B4 − B3)/(B4 + B3)

### Data analysis and statistics

All statistical analyses were conducted primarily in the R software package (v.4.x). Significant differences among groups were assessed using Kruskal–Wallis tests followed by Dunn’s multiple comparison test for post hoc pairwise comparisons. Statistical significance was defined as *P < 0.05*. Pearson correlation analyses were used to evaluate relationships between biological and physical snow parameters. Statistical significance was evaluated after adjustment for multiple comparisons using the Bonferroni correction, and 95% confidence intervals were calculated for fitted relationships.

To evaluate the effects of snow algal distribution and snow physical properties on surface reflectance, we fitted mixed-effects models using broadband reflectance (HDRF area under the curve for 350-1500 nm) as the response variable. We tested alternative representations of algal distribution within the snowpack, including total astaxanthin concentration integrated across the upper 10 cm, biomass depth centroid, and astaxanthin concentrations integrated over different depth intervals.

To distinguish astaxanthin at the immediate snow surface from that clearly located deeper in the snowpack, we tested models combining deeper astaxanthin (3–10 cm) with alternative upper depth intervals (0–1, 0–2, and 0–3 cm). Among the vertically resolved representations tested, the model separating surface (0–1 cm) and deeper (3–10 cm) astaxanthin provided the best fit based on AIC and explained variance (**Table S9**). The selected model was formulated as follows:

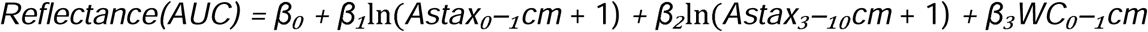

where Astax₀–₁cm and Astax₃–₁₀cm represent integrated astaxanthin concentrations and WC₀–₁cm denotes liquid water content in the uppermost centimeter of the snowpack.

To assess whether pigment depth was associated with surface HDRF independently of total pigment abundance, we fitted an additional model including total astaxanthin concentration (0–10 cm) and astaxanthin depth centroid as predictors.

Astaxanthin concentrations were log-transformed, using ln(x + 1) for depth-resolved concentrations to accommodate zero values. Site was included as a random intercept to account for multiple samples collected within the same location. Model fit was evaluated using marginal and conditional R², AIC, and likelihood-ratio tests where appropriate.

Predictor collinearity was assessed using variance inflation factors (VIF), and model assumptions were evaluated by inspecting residuals.

## Acknowledgments

We are grateful to the USDA US Forest Service (Custer-Gallatin and Deschutes National Forests) and the National Park Service (Glacier National Park) for sampling permits. We are also grateful to the staff at Mt. Bachelor for facilitating access. We thank Anthony J. Zmuda (laboratory of Thomas Niehaus, University of Minnesota) for conducting the HPLC pigment analyses. ChatGPT (OpenAI) was used to improve the clarity and organization of the text and assist with R coding and figure design. All outputs were reviewed and verified by the authors.

## Author contributions

P.A. conceived the study. P.A., J.R.H., and T.L.H. contributed to the study design and conducted field sampling. P.A. performed all data analyses, interpreted the results, prepared the figures, and wrote the original manuscript. All authors critically revised the manuscript and approved the final version.

## Data availability

The 18S rRNA amplicon sequencing data used in this study represent a subset of a larger dataset available in the NCBI Sequence Read Archive (SRA) under BioProject accession PRJNA1474618. BioSample accession numbers for the samples included in the present study are provided in Table S1.

